# Physiological Conditions Evolve Fitter Nitrofurantoin Resistance

**DOI:** 10.64898/2026.12.21.775865

**Authors:** Prerna Singh, Maria Boubia, Brandon Findlay

## Abstract

Antibiotic resistance is an urgent, global health threat, yet our understanding of how resistance evolves is largely based on studies performed in standardized, nutrient-rich laboratory media that do not accurately represent the environments encountered by bacterial pathogens. To determine how physiologically-relevant genotype-environment interactions influence bacterial adaptation we investigated the evolution of nitrofurantoin resistance in both cation-adjusted Mueller-Hinton broth (CA-MHB) and artificial urine media (AUM). Over the course of 80 evolution experiments we found that the collateral sensitivity profile of nitrofurantoin-resistant strains varied markedly by evolution environment (n=16), with AUM leading to higher levels of cross-resistance to levofloxacin and trimethoprim and reduced fitness penalties. Representative populations (CA-MHB, *n* = 4; AUM, *n* = 7) underwent whole-genome sequencing, revealing recurrent mutations in the nitroreductase genes *nfsA* and *nfsB* across both media, consistent with reduced nitrofurantoin activation as a shared resistance mechanism, while mutations affecting the multidrug efflux regulator *emrR* were enriched in AUM-evolved populations. Together, these findings demonstrate that physiologically relevant environments fundamentally alter the phenotypic and genetic pathways of antibiotic resistance evolution. Incorporating host-relevant growth conditions into experimental evolution studies may improve predictions of clinically relevant resistance emergence and inform more effective antimicrobial treatment strategies.

**Graphical Abstract:** 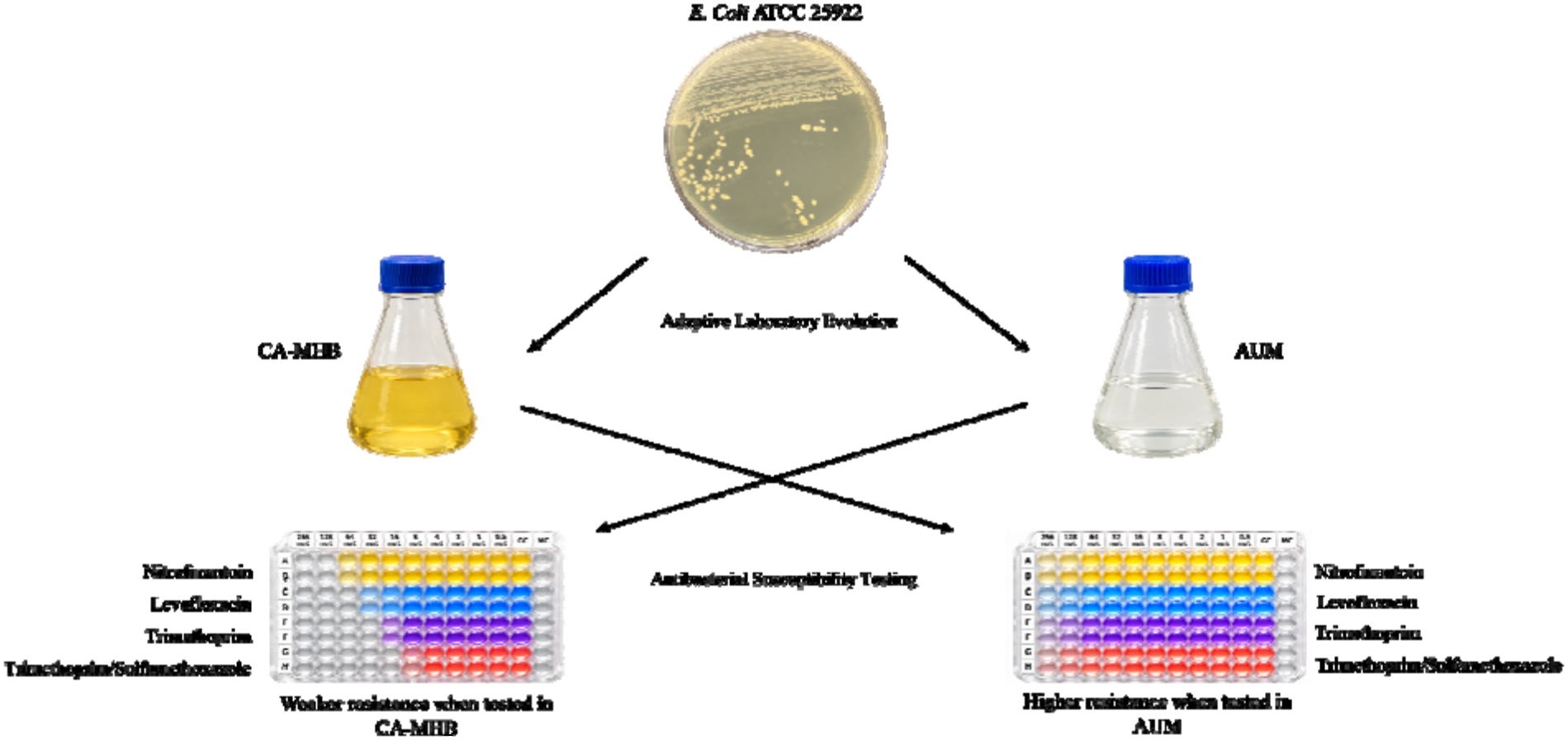

## Introduction

Antimicrobial resistance (AMR) is a global health crisis that compromises the treatment of bacterial infections, increases morbidity and mortality, and imposes substantial socioeconomic costs (Ho et al., 2025). The emergence and persistence of antibiotic resistance is influenced by complex interactions among bacterial pathogens, antimicrobial agents, and host-associated environmental conditions (Roux et al., 2015). Consequently, understanding the evolutionary pathways that drive resistance development and persistence is an important area of research (Singer et al., 2016; Sun, 2025). A major challenge in this field is the development of experimental systems that can reliably predict clinically relevant resistance outcomes and evolutionary trajectories (Theodosiou et al., 2026).

Experimental evolution and antibacterial susceptibility testing (AST) are widely used to investigate resistance development and guide antimicrobial therapy. Standardized AST is routinely performed in cation-adjusted cation-adjusted Mueller-Hinton Broth (CA-MHB), a nutrient-rich medium optimized for reproducibility and inter-laboratory consistency (CLSI M07, 2024; World Health Organization, 1961)). However, increasing evidence suggests that standard laboratory media poorly reflect the conditions encountered by pathogens within the host. Environmental factors like nutrient availability, osmolarity, metabolite composition, antibiotic diffusion, and bacterial physiological state substantially influence antimicrobial susceptibility and bacterial adaptation *in vivo* (Ersoy et al., 2017; Laborda et al., 2024). As a result, susceptibility profiles and evolutionary trajectories observed under laboratory conditions don’t accurately predict clinically relevant outcomes.

Recent studies have demonstrated that media composition can significantly alter antibiotic susceptibility and bacterial physiology, highlighting the importance of host-mimicking conditions for clinically relevant assessment of antimicrobial responses (Belanger et al., 2020; Belanger & Hancock, 2021; Mead et al., 2019; Meerwein et al., 2020; Weber et al., 2020). Incorporation of physiologically relevant components like sodium bicarbonate into susceptibility testing media has been shown to better recapitulate host-pathogen interactions and antibiotic activity (Ersoy et al., 2017). Furthermore, studies have demonstrated that resistance-associated mutations may emerge during adaptation to laboratory environments even in the absence of antibiotic exposure, emphasizing the importance of environmental context in shaping evolutionary outcomes (Knöppel et al., 2017). Genotype-by-environment interactions are important because the fitness effect of antibiotic resistance mutations is not fixed; it depends on the physiological and ecological condition under which bacteria grow. Different resistance mutations, or the same mutation after compensatory evolution, may be favoured in one environment but costly in the another, making single-medium measurements unreliable predictors of resistance persistence and evolutionary trajectories (Hall, 2013). This is especially relevant when discussing urinary tract infections (UTIs) which affect approximately 50% of women and 12% of men during their lifetime (Klumpp et al., 2006; Mlugu et al., 2023). This is due to anatomical and physiological differences between male and female genitalia, most notably the shorter urethra and closer proximity to the rectum in female genitalia (Baimakhanova et al., 2025). The urinary environment contains multiple niches for the bacteria to occupy from urine, bladder surface, or intracellular bladder cells, where aspects of bacterial growth and fitness differed (Madelung et al., 2017). Antibiotic treatment remains central to UTI management, with agents such as nitrofurantoin commonly prescribed for uncomplicated infections, while fluoroquinolones including levofloxacin are often reserved for more complicated cases (Gupta et al., 2011; McGregor et al., 2008). The widespread and empirical use of antibiotics, combined with high recurrence rates of UTI, has contributed to the increasing prevalence of resistant uropathogenic *E. coli* strains (Ku et al., 2024; Mancuso et al., 2023).

In this study, we investigate how environmental conditions shape the evolution of nitrofurantoin (NTR) resistance in *E. coli* populations through a soft agar gradient evolution (SAGE) adaptive laboratory evolution (ALE) system. Bacteria were evolved against four antibiotics frequently prescribed for UTIs nitrofurantoin (NTR; Nitrofuran)(Trenaman et al., 2024), trimethoprim/sulfamethoxazole (SXT, a synergistic combination of diaminopyrimidine and sulfonamide) (Trenaman et al., 2024), trimethoprim (TMP; a diaminopyrimidine), and levofloxacin (LEV; a fluoroquinolone), in both CA-MHB, a standardized media used for *in vitro* evolution and susceptibility studies, and AUM, a urine-mimicking medium. Through a combination of AST and whole genome sequencing we found that while the primary resistance-conferring mutations remain the same in both media, physiologically relevant conditions influence evolutionary trajectories and result in distinct resistance profiles, collateral responses to other antibiotics, and fitness effects.

## Material and methods

### Bacterial strain and growth conditions

*E. coli* ATCC 25922 was used as the ancestral strain in this study. This strain was obtained from Cedarlane Labs (Burlington, Ontario), and stored as −80 °C glycerol stocks when not in use. All experiments were performed at 37 °C. Cation-adjusted Mueller-Hinton broth (CA-MHB) and artificial urine medium (AUM; Brooks & Keevil, 1997)were used as control and test growth media?, respectively. Growth media were supplemented with 5x the initial minimum inhibitory concentration (MIC, determined via susceptibility testing) of the appropriate antibiotic for growth and maintenance of resistant lineages from adaptive laboratory evolution experiments.

### Susceptibility Testing

MICs were measured via the broth microdilution method as recommended by CLSI (CLSI M07, 2024). In brief, a stock solution of the antibiotic of interest was serially diluted in CA-MHB or AUM (Brooks & Keevil, 1997a), Table 2) to achieve a two-fold concentration range from 0.25 mg/L to 128 mg/L for NTR, 0.03125/0.59375 mg/L to 16/304 mg/L for SXT, 0.25 mg/L to 128 mg/L for TMP, and 0.015625 mg/L to 8 mg/L for LEV. The bacterial suspension was adjusted to 0.5 McFarland standard (∼1.0 x 10^8^ CFU/mL) and further diluted to obtain a final inoculum of 1×10^6^ CFU/mL. Wells were loaded with equal volumes of diluted antibiotics and this final inoculum, the 96-well titer plate was incubated at 37 °C for 18-20 hrs, and bacterial growth was assessed visually. The MIC value was recorded as the lowest concentration at which no growth was observed.

### Bacterial Evolution

SAGE plates were set up to produce mutants resistant to concentrations above the clinical breakpoints as previously described (Ghaddar et al., 2018). For evolution to resistance against NTR, SXT, TMP and LEV, an antibiotic concentration gradient 10x the initial MIC was prepared using soft agar. Wild-type *E. coli* ATCC 25922 was allowed to grow across the concentration gradient leading to development of antibiotic-specific resistant mutants at 37 °C for 12 days. Mutants were extracted from within 1 cm of the end of the lanes by pipetting 30 µL of the gel into matching media with the antibiotic of interest at 5x the wild-type MIC (Table 1). Cells were then streaked on agar, and single colonies used to prepare −80 stock and for further experiments. A replicate was considered extinct if no growth was visible after overnight incubation in the antibiotic-supplemented broth medium. All evolution experiments were completed with a minimum of 16 replicates.

**Table 1:** MIC values obtained for wild-type *E. coli* ATCC 25922 against the antibiotics of interest.

| **mg/L** | **NTR** | **SXT** | **LEV** | **TMP** |
|---|---|---|---|---|
| **CA-MHB** | 4 | 0.25/4.75 | 0.03125 | 2 |
| **AUM** | 16 | 0.125/2.375 | 0.0625 | 1 |

**Table 2:** Composition of artificial urine medium (AUM) used in this study (Brooks and Keevil, 1997)

| **Component** | **Amount (g/L)** |
|---|---|
| Peptone | 1 |
| Yeast Extract | 0.005 |
| Lactic Acid | 0.1 |
| Citric Acid | 0.4 |
| Sodium Bicarbonate | 2.1 |
| Urea | 10 |
| Uric Acid | 0.07 |
| Creatinine | 0.8 |
| Calcium Chloride.2H<sub>2</sub>0 | 0.37 |
| Sodium Chloride | 5.2 |
| Iron (II) Sulfate | 0.0012 |
| Magnesium Sulfate.7H<sub>2</sub>0 | 0.49 |
| Sodium Sulfate.10H<sub>2</sub>0 | 3.2 |
| KH<sub>2</sub>PO<sub>4</sub> | 0.95 |
| K<sub>2</sub>HPO<sub>4</sub> | 1.2 |
| Ammonium Chloride | 1.3 |

### Whole genome sequencing

Strains of interest were cultured overnight in respective liquid media (CA-MHB or AUM) supplemented with NTR at a concentration equal to 5x the wild-type MIC. This was followed by genomic DNA extraction using the BioBasic EZ-10 Spin Column Bacterial Genomic DNA Miniprep Kit (cat. no.: BS624) according to the manufacturer’s instructions. Whole-genome sequencing was performed by SeqCenter (Pittsburg, USA) using Illumina NextSeq 2000. Variant calling was performed by SeqCenter using BreSeq (v0.38.1) using default settings (Deatherage & Barrick, 2014). NCBI reference sequence CP009072.1 (*E. coli* ATCC 25922) was used for variant calling.

## Results

### Antibiotics commonly prescribed for uncomplicated UTI exhibit divergent resistance trajectories

The initial susceptibility of the type strain *E. coli* ATCC 25922 to all four antibiotics of interest was consistent with the previously reported reference ranges (Table 1) (Al Qahtani et al., 2025). Evolution against these compounds in SAGE plates readily led to the emergence of resistance above clinical breakpoints (Fig. 1; EUCAST, 2026).

**Figure 1:**
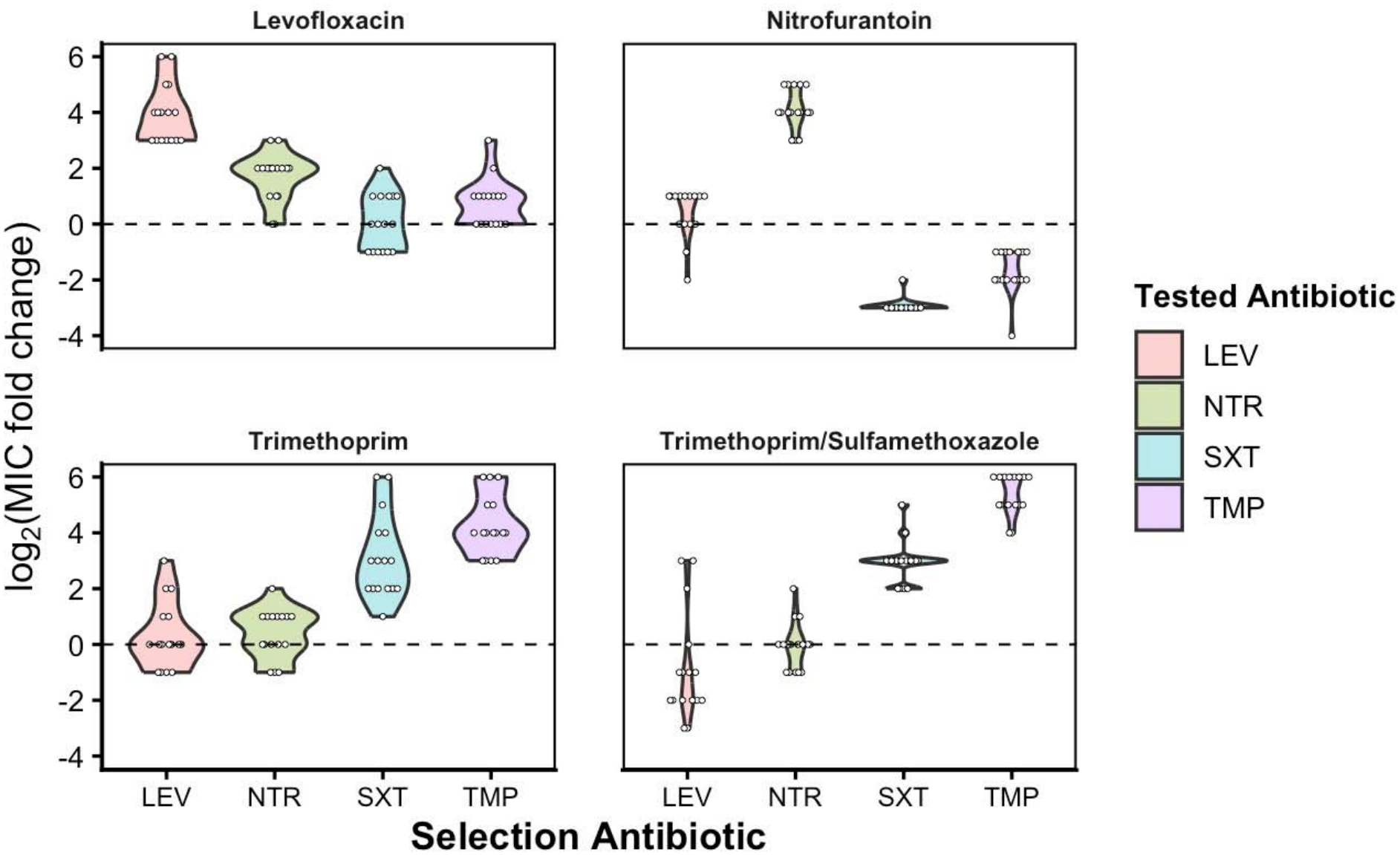
Collateral Phenotypes of CA-MHB evolved replicates: Violin plots showing the log_2_ fold change in MIC of each evolved replicate (*n = 16*) in four different selection antibiotics with respect to the ancestral MIC in CA-MHB. The dotted line represents no change in MIC. LEV: levofloxacin; NTR: nitrofurantoin; SXT: trimethoprim/sulfamethoxazole; TMP: trimethoprim; CA-MHB: Cation-adjusted Mueller Hinton Broth.

We saw cross-resistance to NTR in many of the levofloxacin (LEV), trimethoprim (TMP), and trimethoprim/sulfamethoxazole (SXT) replicates, but significant evidence of TMP and SXT collateral sensitivity following evolution against NTR (Fig. 1, Supplementary Fig. 1). As expected, TMP-resistant replicates showed a substantial 2 to 64-fold increase in MIC against SXT, consistent with TMP being one of the two active agents in SXT.

### Disparate collateral sensitivity profiles following NTR selection in different media

Interested in exploring these collateral sensitivity interactions further, we repeated the NTR evolutionary experiments in AUM, a medium more closely mimics the urinary environment (Brooks & Keevil, 1997). The MIC of AUM replicates were 2-4 fold higher than replicates evolved in CA-MHB, in line with the reduced efficacy of NTR in this media (Table 1). Evolution in AUM led principally to LEV, TMP, and SXT cross-resistance (Fig. 2), with resistance to LEV and SXT increasing in 87.5% of the replicates and TMP resistance rising in just over half. The pronounced collateral susceptibility to TMP and SXT observed in CA-MHB was largely absent when *E. coli* was evolved in AUM (Fig. 2). Collateral sensitivity was infrequently observed in both media, occurring in 2/16 replicates against TMP and SXT, and 1/16 replicates against LEV, TMP, and SXT. Instead, AUM-evolved populations predominantly exhibited cross-resistance to these antibiotics.

**Figure 2:**
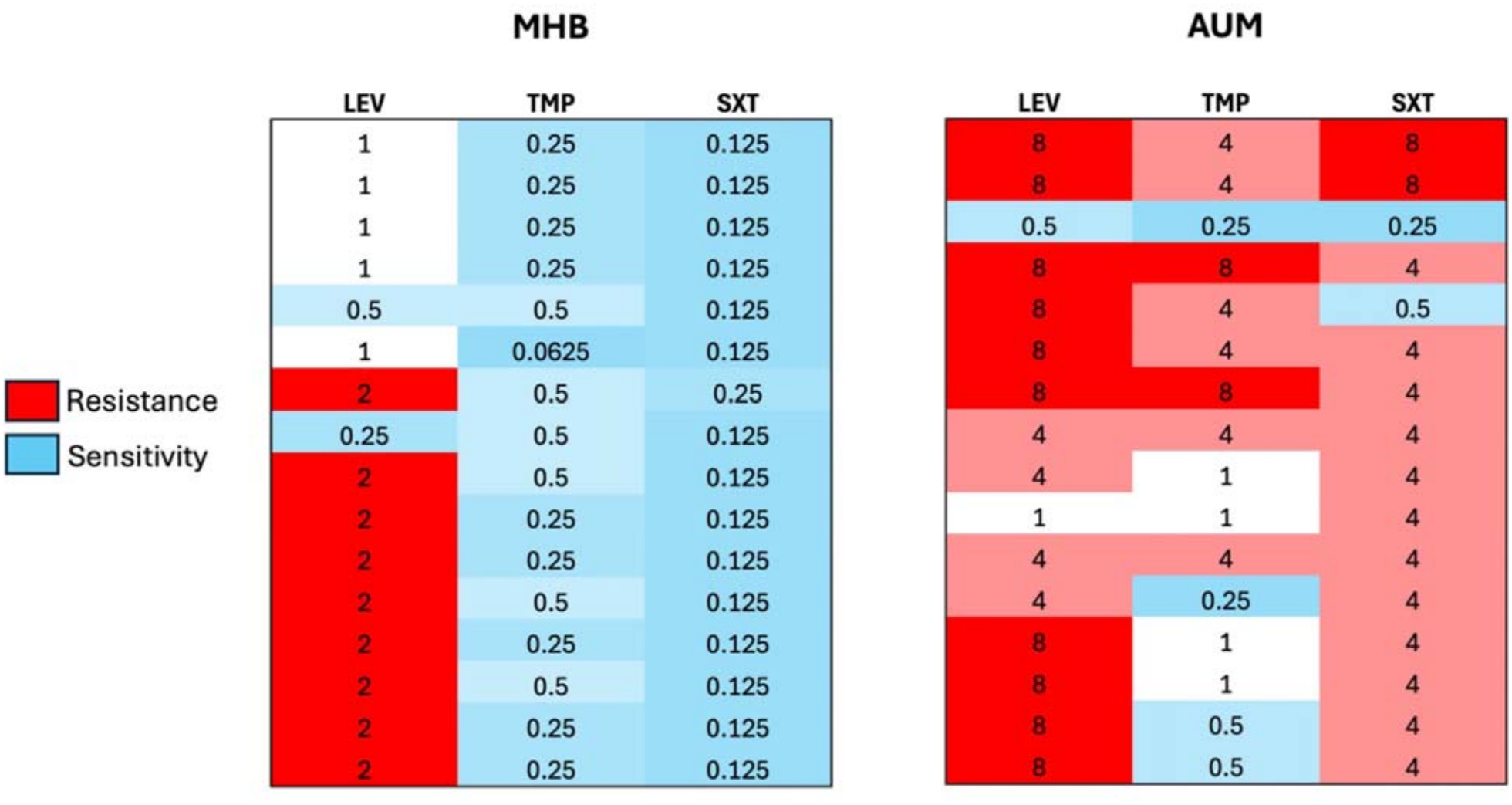
Collateral effect profile of nitrofurantoin-resistant *E. coli* ATCC 25922 replicates. Colour indicates the magnitude of the collateral effect, with fold-change relative to the wild-type recorded in each cell. Red indicates cross-resistance and blue collateral sensitivity. LEV: levofloxacin; TMP: trimethoprim; SXT: trimethoprim/sulfamethoxazole; AUM: Artificial Urine Medium; CA-MHB: Cation-adjusted Mueller Hinton Broth.

### Medium-dependent reversal of NTR susceptibility in AUM-evolved populations

To determine whether the collateral susceptibility profiles of AUM-evolved NTR-resistant replicates were dependent on the susceptibility testing environment, each of the sixteen NTR-resistant populations generated in AUM were tested against the full antibiotic panel in CA-MHB and the resulting MIC fold changes were compared with those previously measured in AUM (Fig. 3). MICs were lower overall when assessed in CA-MHB, with the SXT results shifting from primarily cross-resistant to collaterally sensitive. Most notably, 4/16 replicates with collateral susceptibility to TMP and 4/16 exhibiting unchanged susceptibility in AUM were cross-resistant when tested in CA-MHB, suggesting that collateral susceptibility following nitrofurantoin resistance evolution was dependent on the testing media (Fig. 3).

**Figure 3:**
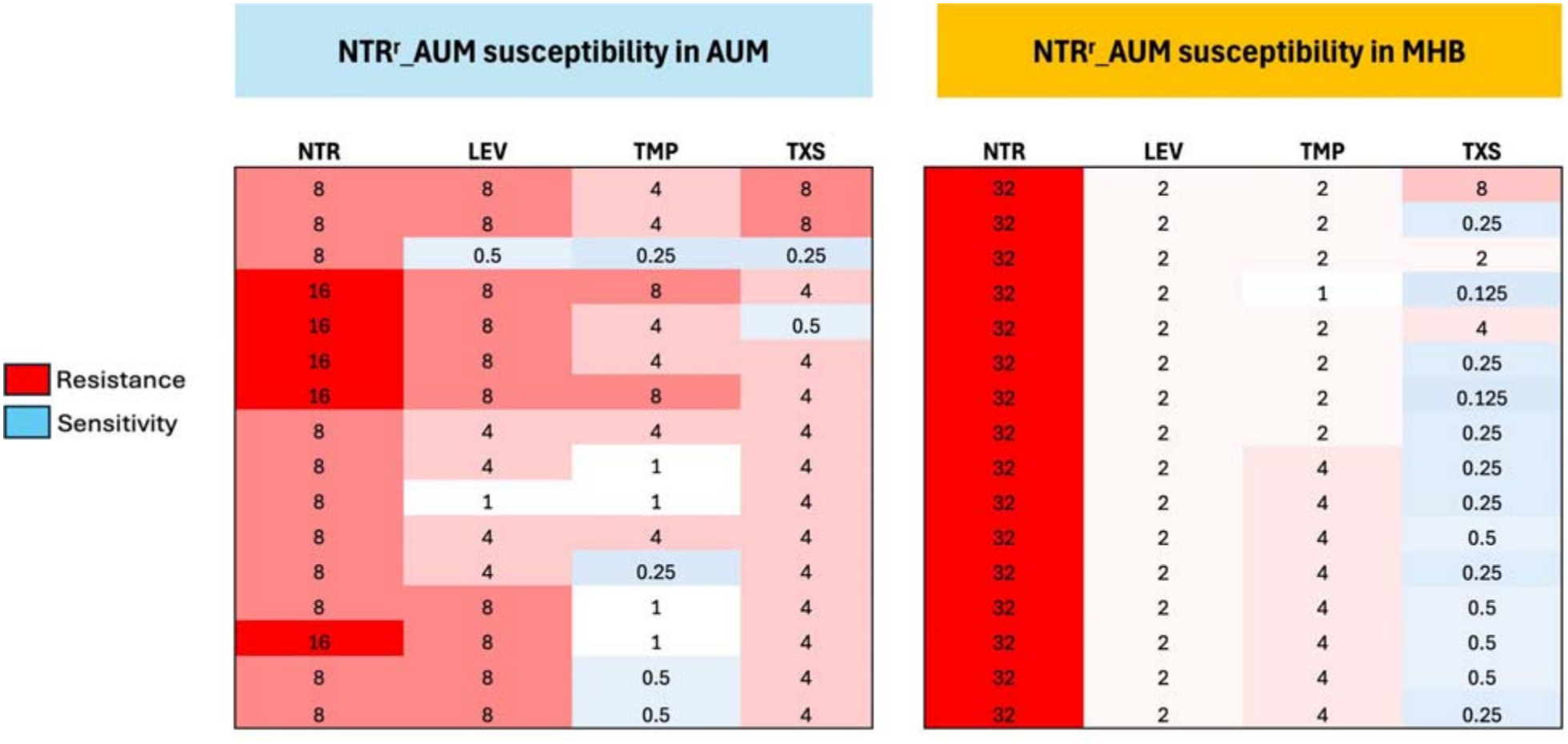
Collateral effect profile of AUM-evolved NTR-resistant *E. coli* ATCC 25922 replicates (*n=16*) in CA-MHB. Colour indicates the magnitude of the collateral effect, with fold-change relative to the wild-type recorded in each cell. Red indicates cross-resistance and blue collateral sensitivity. NTR: Nitrofurantoin; LEV: Levofloxacin; TMP: Trimethoprim; SXT: Trimethoprim/Sulfamethoxazole; AUM: Artificial Urine Medium; CA-MHB: Cation-adjusted Mueller Hinton Broth.

### Resistance-associated fitness trade-offs are influenced by growth environment

To assess the fitness costs associated with NTR resistance, we compared the growth dynamics of evolved populations under antibiotic-free conditions (Fig. 4). NTR-resistant populations evolved in CA-MHB exhibited substantial reductions in growth (median ΔAUC = −2.84), while populations evolved in AUM maintained growth levels comparable to the ancestral strain (median ΔAUC = 0.43).

**Figure 4:**
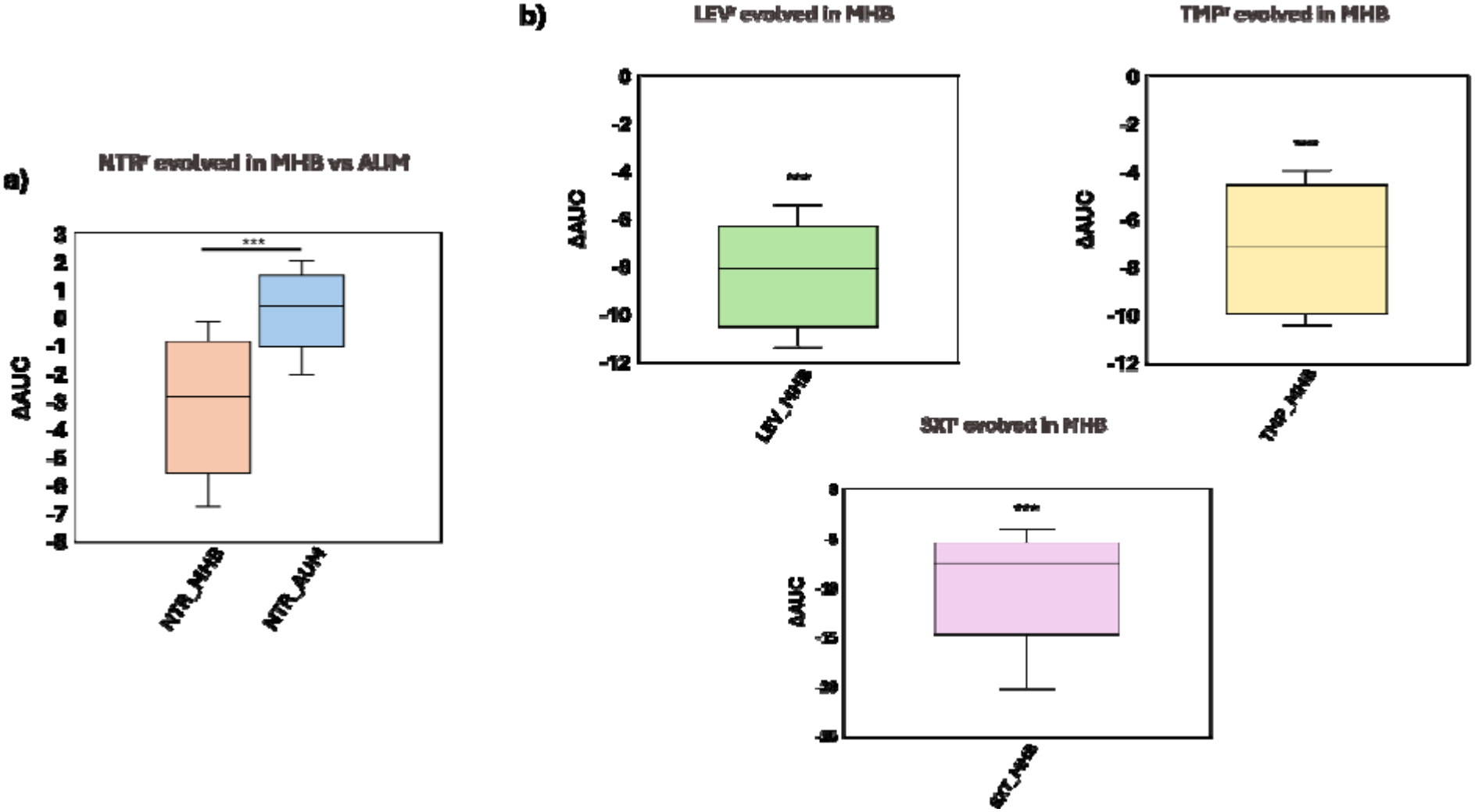
Fitness measured by *in vitro* growth of CA-MHB- and AUM-evolved antibiotic resistant replicates in their respective antibiotic-free medium. Relative bacterial fitness was determined by comparing area under the curve of antibiotic-resistant replicates to their ancestral strain (evolved in flat plates, see “Methods”). NTR: Nitrofurantoin; LEV: Levofloxacin; TMP: Trimethoprim; SXT: Trimethoprim/Sulfamethoxazole; AUM: Artificial Urine Medium; CA-MHB: Cation-adjusted Mueller Hinton Broth. NTR: Nitrofurantoin; LEV: Levofloxacin; TMP: Trimethoprim; SXT: Trimethoprim/Sulfamethoxazole; AUM: Artificial Urine Medium; CA-MHB: Cation-adjusted Mueller Hinton Broth. NTR^r^: Nitrofurantoin-resistant; LEV^r^: Levofloxacin-resistant; TMP^r^: Trimethoprim-resistant; SXT^r^: Trimethoprim/Sulfamethoxazole-resistant

### Whole genome sequencing shows condition-based influence on NTR resistance

To link phenotypic changes to mutations in the bacterial genome, we conducted whole genome sequencing of representative strains with different collateral patterns in CA-MHB (n = 4) and AUM (n = 7) (Fig. 5, Table 3, File S1).

**Figure 5:**
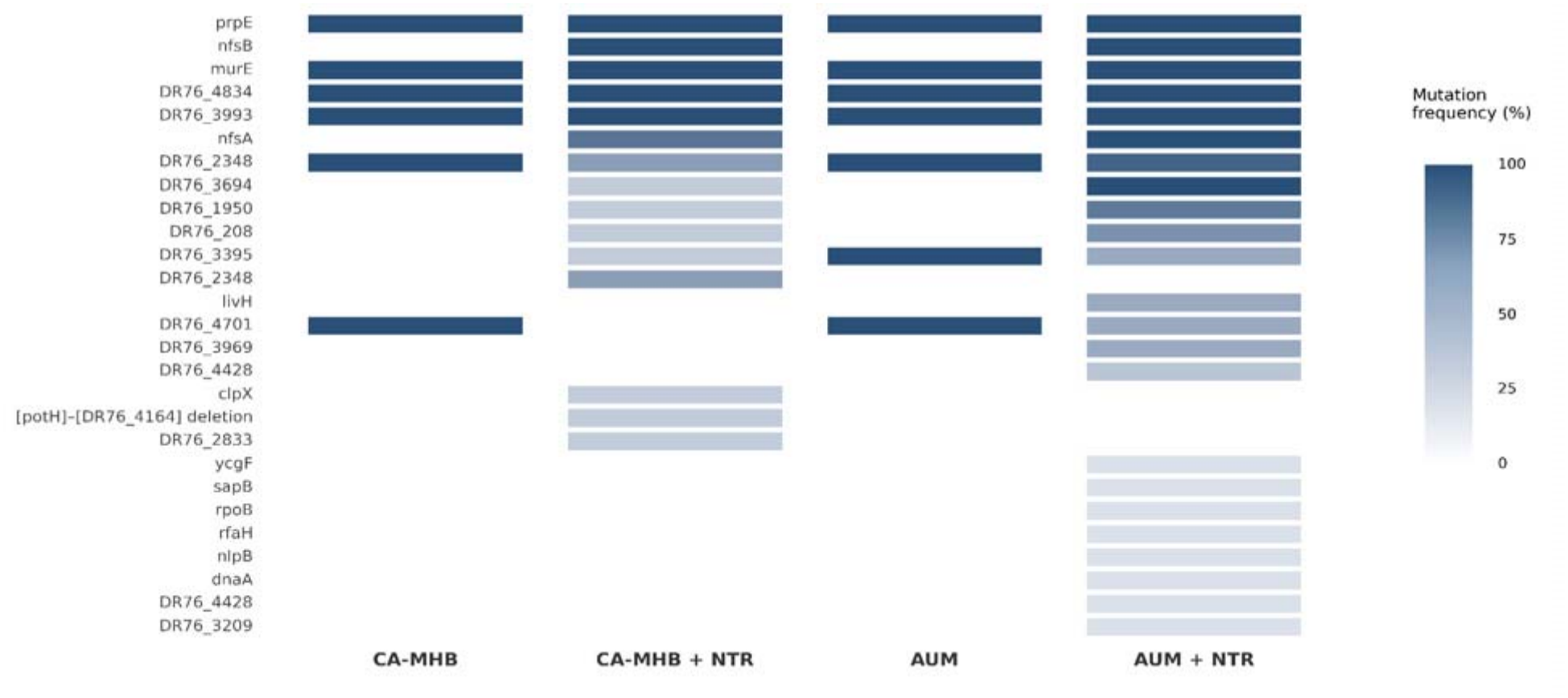
Heatmap representation of the coding region mutations identified in media-evolved populations and their corresponding controls. Heatmap showing the distribution of coding-region mutations detected following evolution in CA-MHB and AUM. For NTR-evolved populations, shading represents the percentage of independently evolved sequenced replicates in which a mutation was detected in the indicated gene or locus, with darker shading representing a higher mutation frequency. CA-MHB_FP and AUM_FP represent the corresponding no-antibiotic passaged controls; filled cells indicate that a mutation in the indicated gene or locus was detected in that control. White cells indicate that no mutation was detected in the corresponding group. Frequencies for NTR-evolved populations were calculated relative to the number of sequenced NTR-evolved replicates within each medium i.e, 4 for CA-MHB, and 7 for AUM.

**Table 3:** SNPs in nitroreductase (nfsA and nfsB) observed in *E. coli* ATCC 25922 replicates evolved in AUM and CA-MHB against NTR.

|  | **CA-MHB** | **Mention in Literature** | **AUM** | **Mention in Literature** |
|---|---|---|---|---|
| **nfsA** | Q191* (CAG -> TAG) | (Thänert et al., 2022) | L155R | No |
|  |  |  | G130D | (Novin et al., 2025) |
|  |  |  | E120* (GAA ->TAA) |  |
|  |  |  | W77R | No |
| **nfsB** | Q101* (CAG ->TAG) | No | A78V | No |
|  | **R121C** | (Dulyayangkul et al., 2024) | **R121C** | (Dulyayangkul et al., 2024) |
|  | V143F | (Hameed P et al., 2018) | C85Y | No |
|  |  |  | R121H | No |
|  |  |  | Y144* (TAT -> TAA) | No |
|  |  |  | G166V | No |
|  |  |  | S185N | No |

Both media uniformly selected for resistance-conferring mutations in *nfsA* and *nfsB* (n=4 for CA-MHB and n=7 for AUM), two nitroreductases responsible for converting NTR from a prodrug to its active form (Table 3) (Mahdizade Ari et al., 2023). All the CA-MHB and AUM isolates, including the no-antibiotic passage control, showed mutations in *prpE*, *murE*, DR76_4834, DR76_3993, DR76_2348, which might indicate either selection due to the SAGE system or prior mutations in the ancestral strain.

As mentioned above, AUM_3 displayed a striking medium-dependent collateral sensitivity profile, with collateral sensitivity to LEV, TMP, and SXT in AUM and cross-resistance to the same three antibiotics in CA-MHB. Three genes were mutated only in this replicate: *sapB* (codes for ABC-transporter associated system), *nlpB* (outer membrane protein assembly and envelope homeostasis), and DR76_3209 (reducer of SoxR, the redox-sensitive transcriptional factor). These gene variants may have contributed to AUM_3’s medium-dependent MIC profile by altering polyamine homeostasis, envelope properties, and redox-regulated drug influx/efflux., One probable explanation is that envelope effects favor greater susceptibility in AUM, whereas SoxRS-associated changes contribute to resistance in CA-MHB. The Sox circuit would normally activate during oxidative stress in AUM, enabling SoxS dependent induction of OmpF-suppressing RNA *micF* and the AcrAB efflux pump (Chou et al., 1993; Gerstel et al., 2020). The cross-resistance observed in CA-MHB is consistent with reduced OmpF-mediated influx contributing to the phenotype (Alzayn et al., 2021). However, the direct contribution of each variant remains untested.

Parallel evolution was observed in both CA-MHB- and AUM-evolved populations primarily through recurrent mutations in the nitroreductase genes *nfsA* and *nfsB* (Fig. 5). Efflux mutations were more prevalent in AUM, with 5/7 AUM replicates and 1/4 CA-MHB replicates inactivating the negative repressor of the EmrAB-TolC pump, *mprA/emrR*. Evolution in AUM was in general associated with more mutations than evolution in CA-MHB (37 SNPs vs 4), across disparate molecular functions (Fig. 6, File S1). Among the deleted mutations, AUM-evolved populations included genes annotated to branched-chain amino-acid transport, RNA polymerase function, and replication initiation, whereas CA-MHB-evolved populations included mutations in *clpX*, which encodes an ATP-dependent unfoldase involved in ClpXP protein quality control. These annotations suggest differences in the functional classes of mutated genes between the two evolution conditions.

## Discussion

Understanding how antibiotic resistance evolves under physiologically relevant conditions is essential for improving predictions of resistance emergence during infection. In this study, we demonstrate that the environment in which *Escherichia coli* evolved significantly influenced both the phenotypic and genetic trajectories leading to NTR resistance. The evolution of resistance in cation-adjusted Mueller-Hinton broth (CA-MHB) and artificial urine medium (AUM) led to disparate collateral susceptibility profiles, fitness costs, and adaptive mutations. Furthermore, collateral susceptibility phenotypes depended on the testing environment, with populations exhibiting cross-resistance in AUM appearing collaterally sensitive in CA-MHB. This discrepancy raises concerns about the extent to which susceptibility profiles determined under standard laboratory conditions reflect bacterial responses in the urine.

Collateral sensitivity, in which resistance to one antibiotic increases susceptibility to another, has been proposed as a potential strategy to limit the emergence of antibacterial resistance (Imamovic & Sommer, 2013). However, the predictability of collateral susceptibility relationships remains challenging, as these interactions can vary with bacterial genetic background, physiological state, and environmental conditions (Allen et al., 2021; Laborda et al., 2022; Pereira et al., 2023; Podnecky et al., 2018; Soley et al., 2023). We found that NTR-resistant *E. coli* populations evolved in AUM exhibited CS profiles that were reproducibly and substantially different than those evolved in CA-MHB. Evolution in CA-MHB frequently generated collateral sensitivity to trimethoprim and trimethoprim/sulfamethoxazole, while evolution in AUM predominantly resulted in cross-resistance to levofloxacin, trimethoprim, and trimethoprim-sulfamethoxazole (Fig. 2). This influence of media on evolutionary pathway is consistent with prior work demonstrating that environmental conditions can influence collateral effects observed in *E. coli* (Allen et al., 2021). In a complementary example of a drug-pair relationship in uropathogenic *E. coli*, trimethoprim selection has been shown to reduce susceptibility to nitrofurantoin (James et al., 2024). These contrasting outcomes suggest that collateral susceptibility profiles generated under standard laboratory conditions may differ from those arising under conditions representative of the urinary environment. Previous studies in *E. coli* and other Gram-negative bacteria show that growth conditions can substantially alter measured MICs, bactericidal activity, persistence, and antibiotic interactions (Davis et al., 2024; Hubbard et al., 2019; Pinet et al., 2015). In *E. coli*, medium composition can also influence the isolation of antibiotic-resistant mutants and the fitness profiles they exhibit (Davis et al., 2024; Hubbard et al., 2019; Loose et al., 2020; Urbaniec et al., 2023).

The contrasting collateral responses were accompanied by marked variation in fitness costs. NTR resistance in *E. coli*, commonly associated with mutations in the nitroreductase genes *nfsA* and *nfsB*, has been reported to impose variable fitness costs. Sandegren *et al*. demonstrated 6% reduction in growth rates among NTR-resistant *E. coli* isolates (Sandegren et al., 2008), whereas Vallée *et al*. found no statistically significant differences in doubling times between NTR-resistant uropathogenic *E. coli* isolates and their susceptible ancestors (Vallée et al., 2023). Consistent with this environment-dependent variation, we observed marked differences in the growth-associated fitness costs of NTR-resistant populations evolved in CA-MHB and AUM measured in antibiotic-free CA-MHB and AUM, respectively. While CA-MHB-evolved populations exhibited substantially reduced growth under antibiotic-free conditions (median ΔAUC = −2.84), AUM-evolved populations maintained growth comparable to the ancestral strain (median ΔAUC = 0.43). The simultaneous observation of reduced fitness costs and increased cross-resistance in AUM-evolved populations suggests that adaptation in physiologically relevant environments may facilitate the persistence of multidrug-resistant lineages, even after antibiotic exposure has ceased (Brolund et al., 2010; Sundqvist et al., 2010).

Whole-genome sequencing identified shared and environment-associated mutations that may contribute to the observed resistance phenotypes. Consistent with previous studies (Kettlewell et al., 2024; Pereira et al., 2023; Podnecky et al., 2018; Vallée et al., 2023), many of these mutations introduced premature stop codons, suggesting a shared mechanism of resistance involving the loss of nitroreductase activity and consequently reduced NTR activation (Table 3). Notably, the R121C substitution in NfsB was independently identified in both evolutionary environments and has previously been associated with reduced nitroreductase activity (Dulyayangkul et al., 2024; Kettlewell et al., 2024). Previous studies have demonstrated that inactivation of *nfsA* alone produces relatively modest increases in NTR MICs, whereas combined inactivation of *nfsA* and *nfsB* can result in substantially higher MICs, reaching 128 mg/L in experimentally constructed *E. coli* mutants (Vallée et al., 2023). This is consistent with the elevated NTR MICs observed in our evolved populations, which ranged from 16-128 mg/L in CA-MHB-evolved populations and 128-256 mg/L in AUM-evolved populations (when tested in their respective evolutionary media). *nfsA* and *nfsB* mutations likely explain nitrofurantoin resistance, but their effect on susceptibility to LEV, TMP, or SXT is unclear. Beyond the conserved nitroreductase pathway, several adaptive mutations differed between environments. Most notably, deletions affecting *mprA* (*emrR*), a repressor of the EmrAB-TolC multidrug efflux pump, were more common among AUM-evolved populations (5/7 AUM replicates vs 1/4 CA-MHB replicates). These findings are consistent with those of (Podnecky et al., 2018), who reported that 7 of 10 NTR-resistant clinical UTI-derived *E. coli* mutants acquired mutations in *mprA* (*emrR*) alongside mutations in the nitroreductase genes. Although nitroreductase inactivation remains the predominant mechanism of NTR resistance in clinical uropathogenic *E. coli*, additional resistance-associated mechanisms involving multidrug efflux systems, such as *oqxAB*, have also been reported (Mottaghizadeh et al., 2020; Novin et al., 2025; Vallée et al., 2023; Zhang et al., 2018). Together, these observations suggest that increased efflux is an important component of NTR resistance in AUM and host environments.

Analysis of the KEGG-based functional annotations between CA-MHB and AUM sheds light on the forces driving adaptation in the two media (Table S1). The AUM-associated gene set encompassed a wide range of annotated functions, including nutrient transport, DNA replication, and transcription-associated processes, whereas the CA-MHB-associated gene set showed a more limited distribution of additional functional annotations, most notably the ATP-dependent protein quality control enzyme ClpX. The lower nutrient content and more stringent nature of AUM likely enhances the stress cells face, requiring adaptation in multiple physiological processes in addition to the primary NTR resistance pathway.

In addition to the influence of the growth medium, the adaptive laboratory evolution (ALE) experimental framework we used may have contributed to the diversity of mutations observed (Van Den Bergh et al., 2018). Unlike conventional stepwise evolution experiments, the Soft Agar Gradient Evolution (SAGE) approach exposes bacterial populations to a continuous antibiotic gradient, allowing cells to experience a broad range of selective pressures simultaneously (Ghaddar et al., 2018). Such gradients may preserve larger genetic diversity during adaptation and facilitate the emergence of multiple adaptive solutions (Baym et al., 2016) and better map to clinical resistance patterns (Chowdhury et al., 2025). In our study, mutations in *prpE, murE*, and a few additional loci were also detected in no-antibiotic evolution controls, suggesting that some genetic changes may reflect adaptation to experimental growth and ALE conditions rather than NTR selection alone. Combined with host-relevant environmental conditions, this experimental design provides a useful framework for investigating potentially clinically relevant evolutionary trajectories that may not be captured using other laboratory evolution approaches.

## Conclusion

In conclusion, this study demonstrated that the growth environment is an influential determinant of the environmental trajectory of NTR resistance in *Escherichia coli.* Although the primary mechanism of nitrofurantoin resistance was conserved in both growth media, the phenotypic and genotypic consequences of resistance evolution differed. Populations evolved in AUM and CA-MHB exhibited distinct levels of nitrofurantoin resistance, collateral susceptibility profiles, fitness costs and mutational patterns. AUM-evolved resistant populations exhibited broader cross-resistance and lower fitness costs. CA-MHB-evolved populations displayed collateral sensitivity to trimethoprim-based therapies, including trimethoprim and trimethoprim-sulfamethoxazole, but incurred a greater fitness burden. Importantly, collateral susceptibility profiles also varied with the testing environment (AUM vs CA-MHB), highlighting that resistance phenotypes observed under standard laboratory conditions may not accurately reflect those expressed in urine-like environments. Collectively, these findings emphasize the importance of environmental context in shaping both the phenotypic and genomic outcomes of antibiotic resistance evolution. The results suggest that conventional laboratory media may not fully capture resistance dynamics occurring in host-relevant environments. Incorporating physiologically relevant conditions into experimental evolution and antimicrobial susceptibility testing frameworks may therefore improve the clinical relevance of resistance predictions and inform more effective therapeutic strategies.

## Data Availability Statement

Sequencing data associated with this work may be found under BioProject PRJNA1561505

## Acknowledgments

This study was funded by the Fonds de recherche du Québec-Santé (FRQS) (269182). PS is supported by the Lallemand Graduate Fellowship in Bioprocessing. We thank Dr. L. Freeman for helpful discussions.

## Disclosure

The author(s) report no conflicts of interest in this work.

In preparation of this manuscript, the author(s) used “Gemini” for language refinement, improving coherence, and grammatical corrections. AI-assisted suggestions were critically reviewed and revised by all authors who retain full responsibility for the content in this manuscript.

