## Supplementary Materials for "Physiological Conditions Evolve Fitter Nitrofurantoin Resistance"

**Supplementary File S1:** [**Mutation Table**](https://liveconcordia-my.sharepoint.com/:x:/g/personal/brandon_findlay_concordia_ca/IQCWjnaMv_WKRL_X_jjAmbQoAf8mQeXSf5U2_W1udK5jJQQ?e=yY4df0)

**Table S1: Comparative summary of KEGG orthology assignments and pathway association in AUM and MHB.**

| **Condition** | **KEGG pathway** | **KO** | **Gene** | **Functional annotation** |
| --- | --- | --- | --- | --- |
| AUM | ABC transporters | K01997 | *livH* | Branched-chain amino-acid transporter permease |
| AUM | ABC transporters | K19227 | *sapB* | Cationic peptide transport permease |
| AUM | Cell cycle-*Caulobacter* | K02313 | *dnaA* | Chromosomal replication initiator |
| AUM | RNA polymerase | K03043 | *rpoB* | DNA-directed RNA polymerase beta subunit |
| AUM | Cationic antimicrobial peptide resistance | K19227 | *sapB* | Same peptide-transport KO as above |
| AUM | Two-component system | K02313 | *dnaA* | Same replication-related KO as above |
| AUM | Quorum sensing | K01997 | *livH* | Same amino-acid-transport KO as above |
| MHB | Cell cycle – Caulobacter | K03544 | *clpX* | ATP-dependent Clp protease ATP-binding subunit |

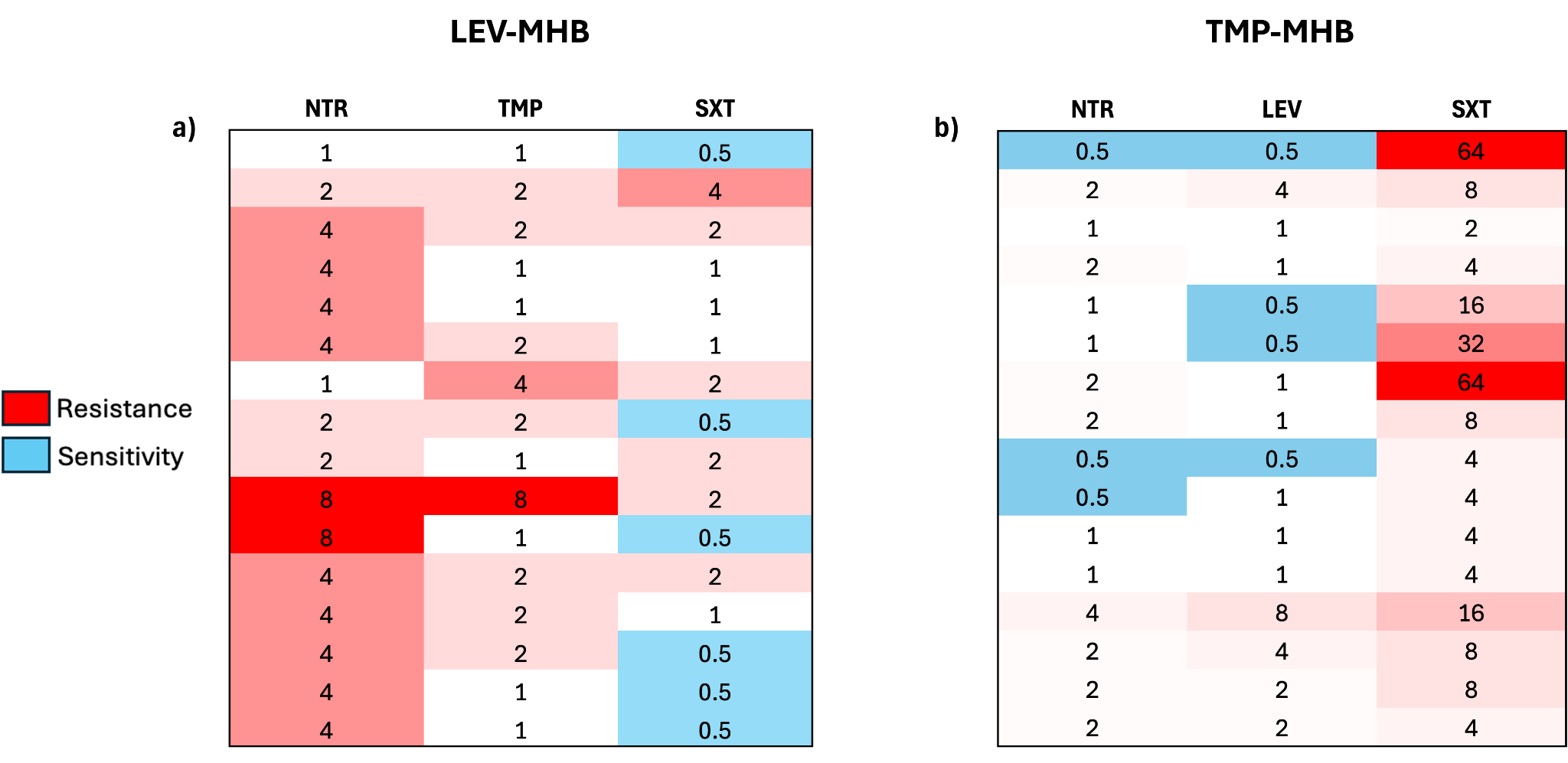

**Figure S1:** Collateral effect profile of, a) levofloxacin-resistant, and b) trimethoprim-resistant *E. coli* ATCC 25922 replicates (*n=16*) evolved in MHB. Color indicates the magnitude of the collateral effect, with fold-change relative to the wild-type recorded in each cell. Red indicates cross-resistance and blue collateral sensitivity. Trimethoprim (TMP) MIC was considered among trimethoprim/sulfamethoxazole (SXT). NTR: Nitrofurantoin; LEV: Levofloxacin; TMP: Trimethoprim; SXT: Trimethoprim/Sulfamethoxazole; MHB: Mueller Hinton Broth.

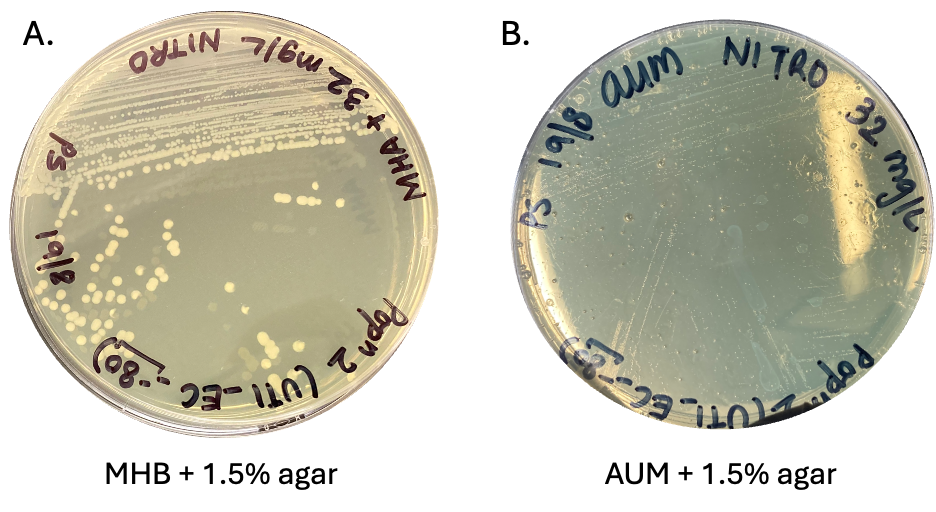

**Figure S2:** Growth on MHA and AUM medium. Demonstration of the same *E. coli* clinical population streaked on (A) MHB and (B) AUM with 1.5% agar and 32 mg/L nitrofurantoin. The opaque light yellow colonies on MHA are visually distinct from the translucent white colonies of *E. coli* on AUM agar medium.

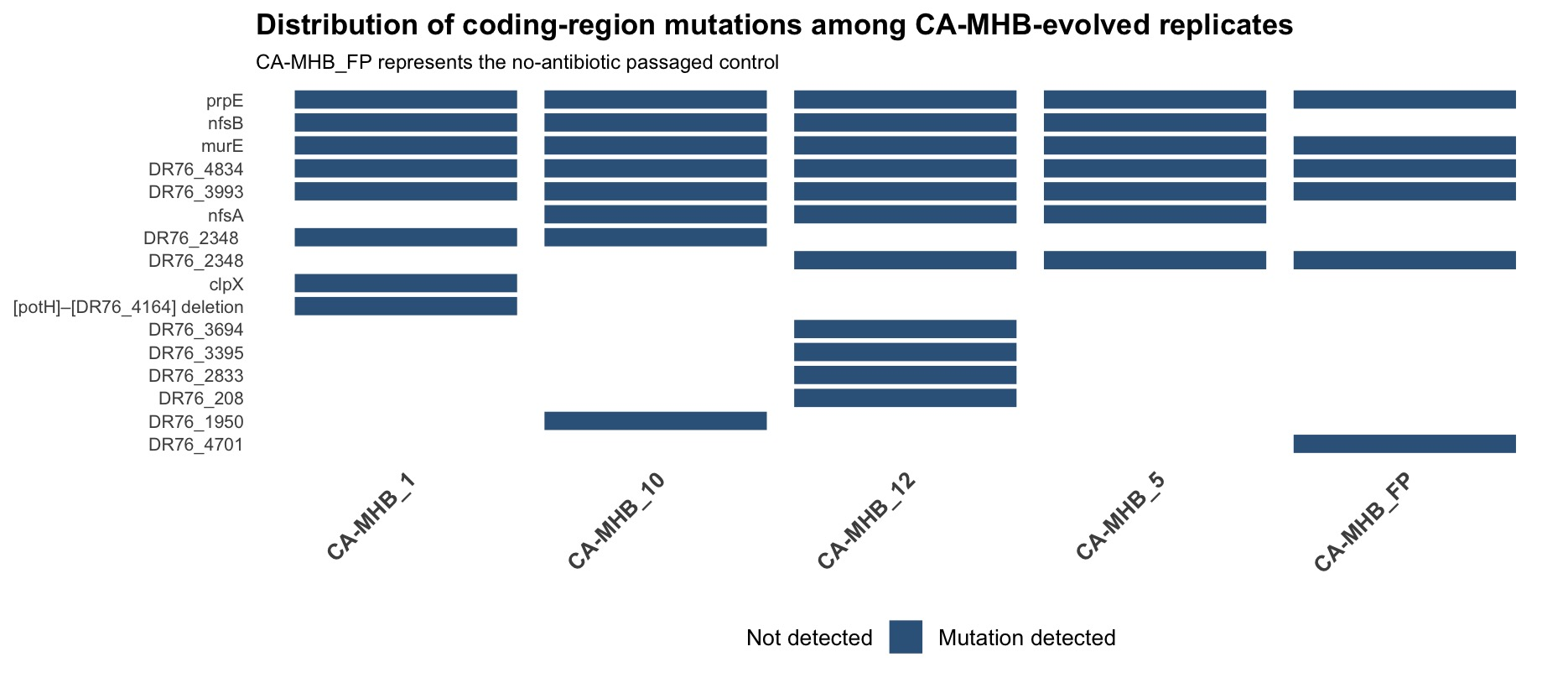

**Figure S3:** The heatmap represents mutations observed in four replicates evolved against nitrofurantoin in CA-MHB medium. The Y-axis shows the genes, and the X-axis shows the evolved replicates. Blue coloured bars show the detected mutations, whereas no bars corresponding to the genes on Y-axis show absence of mutation. CA-MHB_FP: Bacterial replicates evolved in antibiotic-free medium; CA-MHB_1, CA-MHB_10, CA-MHB_12, CA-MHB_5: bacterial replicates evolved in antibiotic-rich medium.

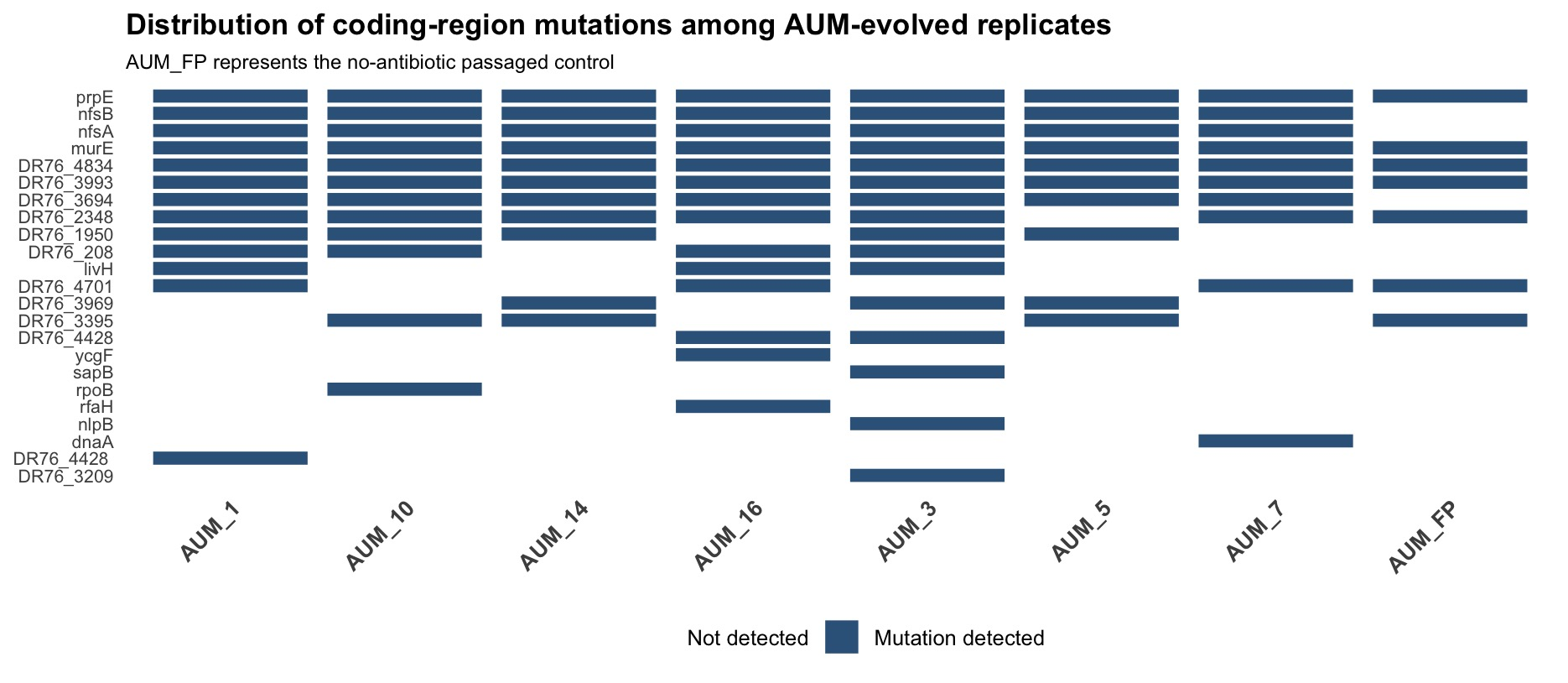

**Figure S4:** This heatmap represents shared mutations observed in seven replicates evolved against nitrofurantoin in AUM medium. The graph has genes on the Y-axis and replicates on the X-axis. Blue coloured bars show the detected mutations, whereas no bars corresponding to the genes on Y-axis show absence of mutation. AUM_FP: Bacterial replicates evolved in antibiotic-free medium; AUM_1, AUM_10, AUM_14, AUM_16, AUM_3, AUM_5, and AUM_7: Bacterial replicates evolved in antibiotic-rich medium.
